# Targeted antibiotic selection during primary isolation to prevent diagnostic oversight of macrolide-resistant *Rhodococcus equi* in tracheal wash samples

**DOI:** 10.64898/2026.12.02.770968

**Authors:** Yuta Kinoshita, Mariela Scortti, Jorge Val Calvo, Masato Sato, Wataru Sato, Akiko Hirama, José A. Vázquez-Boland

**Author notes:** Correspondence to: Yuta Kinoshita, Microbiology Division, Equine Research Institute, Japan Racing Association, 1400-4 Shiba, Shimotsuke, Tochigi 329-0412, Japan.

## Abstract

**Background:** Antimicrobial therapy combining a macrolide and rifampicin is the cornerstone for treating *Rhodococcus equi* foal pneumonia, but emerging macrolide resistance poses a severe clinical threat. Single-colony selection, or picking only a few colonies, is routinely used for antimicrobial susceptibility testing of *R. equi*, but it may underestimate resistance in mixed bacterial populations.

**Objectives:** To assess the risk of conventional selection of single or a few colonies for missing macrolide-resistant *R. equi* from tracheal wash samples, and assess the utility of targeted selective media.

**Study design:** *In vitro* experimental and probabilistic modelling study.

**Methods:** Among 364 clinical tracheal wash specimens from foals, 233 were *R. equi*-positive, and six confirmed to contain macrolide-resistant isolates were analysed. Thirty-two *R. equi* colonies per sample were randomly selected and subcultured onto nonselective blood agar, and subsequently onto macrolide-supplemented agar to determine the proportion of resistant isolates. Exact 95% confidence intervals (CIs) were computed, and the probability of missing resistance was modelled for varying picked colony numbers.

**Results:** The proportion of macrolide-resistant *R. equi* strains per sample ranged from 0.0% (95% CI: 0.0–10.9%) to 40.6% (23.7–59.4%). Even when picking ten colonies, the modelled probability of missing resistance remained up to 72.8% (range: 0.5%–72.8%) among samples yielding resistant colonies by random picking (4/6). In the remaining two samples, resistance was detected only by direct plating onto erythromycin-containing agar.

**Main limitations:** The number of clinical samples positive for macrolide-resistant *R. equi* tested in this study was small (n=6).

**Conclusions:** Standard selection of a single or a few colonies carries a high risk of missing macrolide-resistant *R. equi* from tracheal wash samples, potentially causing clinical treatment failure and environmental contamination. Therefore, primary diagnostic screening should incorporate macrolide-supplemented selective media. This simple and cost-effective approach reliably detects resistant subpopulations without colony-selection bias.

## 1. INTRODUCTION

*Rhodococcus equi* is a major cause of severe pyogranulomatous pneumonia in foals.^1^ Although the combination of a macrolide and rifampicin remains the cornerstone of antimicrobial therapy,^2^ the global emergence of macrolide (and multidrug)-resistant *R. equi* poses a critical threat to equine clinical practice. ^3,4^

Because foals are infected with *R. equi* through the inhalation of environmental bacteria, co-infections involving multiple strains with distinct genetic backgrounds could occur within a single host.^5-7^ In routine diagnostic laboratories, antimicrobial susceptibility testing is frequently performed on a limited number of colonies, or even a single colony prioritised for rapid identification and automated testing.^8^ Consequently, if a clinical sample contains both macrolide-susceptible and macrolide-resistant strains, picking only one or a few colonies carries a substantial risk of missing the resistant isolate by chance.

Our recent experience as part of the international surveillance effort for macrolide (and multidrug)-resistant *R. equi*^3,9^ suggested that the above scenario may actually lead to the underestimation of resistance. The aim of this study was to quantify this diagnostic blind spot by evaluating the proportion of resistant isolates among multiple colonies recovered from tracheal wash samples recently identified as positive for macrolide-resistant *R. equi* in Japan. The study also proposes the routine use of macrolide selection in agar plates to avoid missing resistant *R. equi* during primary isolation.

## 2. MATERIALS AND METHODS

### 2.1 Clinical samples

A total of 364 tracheal wash samples collected from foals with clinical signs of pneumonia in Japan between 2024 and 2026 were utilised for this study. The samples were primarily collected at the time of initial clinical diagnosis and stored at -20°C before use. Out of the tracheal wash samples, 233 samples were positive for *R. equi* isolation and six samples were ultimately confirmed to contain macrolide-resistant *R. equi* by using 2µg/mL of erythromycin-containing NANAT (nalidixic acid, novobiocin, actidione, and potassium tellurite) agar plate. These six confirmed samples were subsequently subjected to further analysis to investigate intra-sample resistance heterogeneity.

### 2.2 Primary culture and colony random selection

Primary culture was performed to isolate *R. equi* by inoculating the tracheal wash samples onto standard NANAT agar^10^ and incubated at 30°C for 48 hours. Subsequently, 32 morphologically consistent *R. equi* colonies from each of the six samples were randomly selected and subcultured onto nonselective 5% horse blood agar plate to obtain each pure culture.

### 2.3 Evaluating macrolide resistance

To evaluate macrolide resistance, the 32 isolates from each sample were again subcultured onto erythromycin (2µg/mL)-containing NANAT agar plate (Figure 1). The concentration of 2 µg/mL erythromycin was selected because it substantially exceeds the epidemiological range of MIC for *R. equi* strains (typically ≤0.5 µg/mL),^11,12^ thereby completely inhibiting susceptible populations while allowing unrestricted growth of resistant strains harbouring *erm*(46) gene (MIC >8 µg/mL).^13^ Growth of colonies was recorded after incubation at 30°C for 72 hours. To ensure the reliability of the selective media, macrolide-susceptible *R. equi* (in-house stocked strain *R. equi*-177) and -resistant *R. equi* R22K52, which was reported in our previous study,^3^ were used as controls, confirming complete growth inhibition and unrestricted growth, respectively.

**Fig. 1.**
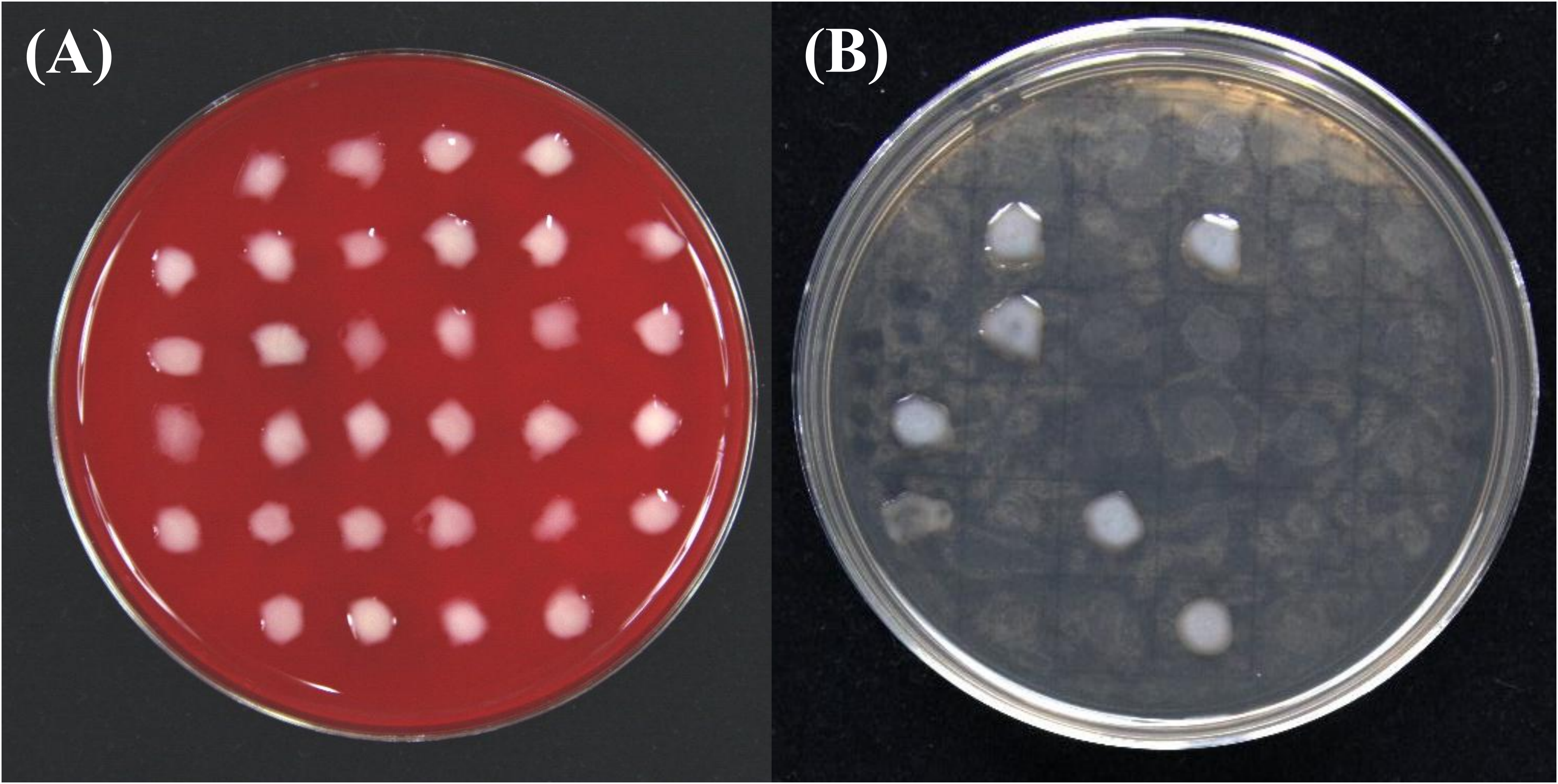
Visual discrimination of macrolide-resistant *Rhodococcus equi* within a heterogeneous population. Thirty-two randomly picked colonies from a single tracheal wash sample were subcultured onto (A) nonselective 5% horse blood agar, demonstrating unrestricted growth of all isolates, and (B) selective NANAT agar supplemented with 2µg/mL erythromycin, allowing growth exclusively of macrolide-resistant isolates while completely inhibiting susceptible colonies.

### 2.4. Statistical analysis

The proportion of macrolide-resistant colonies per sample was calculated as the number of colonies growing on erythromycin-containing NANAT agar divided by 32. Exact (Clopper–Pearson) 95% confidence intervals were computed for each proportion. For samples in which resistant colonies were recovered, the probability of failing [P_(miss)_] to detect a resistant colony when *n* colonies are picked at random was modelled as: P_(miss)_ = (1 – p)^n^, where p is the observed proportion of resistant colonies and n is the number of colonies selected. For samples in which no resistant colonies were detected (0/32), the observed proportion was zero; however, this was not interpreted as evidence that the true resistant fraction was zero, because the upper limit of the two-sided 95% Clopper–Pearson interval (equivalent to a one-sided 97.5% upper confidence bound) was 10.9%. Statistical analyses were performed using GraphPad Prism v11.1.0 (GraphPad Software, San Diego, CA, USA).

### 2.5 Resistance determinants and antimicrobial susceptibility testing

Representative isolates from each sample were examined for the presence of macrolide resistance genes, both *erm*(46) and *erm*(51), by real-time PCR^14^ and sequenced for the *rpoB* gene to identify mutations associated with rifampicin resistance using described primer set.^11^ In addition, antimicrobial susceptibility testing was performed using custom frozen microdilution plates (Eiken Chemical Co., Ltd., Tokyo, Japan) to determine minimum inhibitory concentrations (MICs) for rifampicin, clarithromycin, azithromycin, doxycycline, and minocycline, which are treatment options for *Rhodococcus equi* pneumonia.

## 3. RESULTS

### 3.1 Proportion of macrolide-resistant *R. equi* within tracheal wash samples

The resistance profiling is summarised in Table 1. The proportion of macrolide-resistant *R. equi* isolates within individual tracheal wash samples varied widely, ranging from 0.0% (0/32 colonies) to 40.6% (13/32 colonies). Even in the sample with the highest resistance rate (TW26-99), susceptible strains constituted the majority (59.4%) of the bacterial population. The 95% confidence intervals for the per-sample resistant proportions are given in Table 1. Notably, the two samples with no resistant isolates among 32 picked colonies (TW24-72, TW25-07) still carried an upper 95% confidence bound of 10.9% for the true resistant fraction.

**Table 1.** Proportion of macrolide-resistant *Rhodococcus equi* in individual tracheal wash samples and resistance profiles of representative strains.

| Tracheal wash ID | Year of Isolation | Foal Age (days)<br>at sample collection | Number of macrolide resistant<br>out of 32 colonies (%; 95% Cl) | Representative strain ID† | Resistance determinant |  | MIC (µg/mL)* |  |  |  |  |
|  |  |  |  |  | Macrolide resistance gene | *rpoB* gene point mutation | RFP | CAM | AZM | DOXY | MINO |
|---|---|---|---|---|---|---|---|---|---|---|---|
| TW24-72 | 2024 | 44 | 0 (0%; 0–10.9%) | R24N72 | *erm* (46) | Ser521Phe | >8 | >8 | >16 | 2 | 0.25 |
| TW25-04 | 2025 | 59 | 1 (3.1%; 0.1–16.2%) | R25N03 | *erm* (46) | Ser521Phe | >8 | >8 | >16 | 2 | 0.25 |
| TW25-05 | 2025 | 37 | 1 (3.1%; 0.1–16.2%) | R25N04 | *erm* (46) | None | 0.25 | >8 | >16 | 2 | 0.5 |
| TW25-07 | 2025 | 47 | 0 (0%; 0–10.9%) | R25N05 | *erm* (46) | Ser521Phe | >8 | >8 | >16 | 2 | 0.25 |
| TW25-76 | 2025 | 61 | 7 (21.9%; 9.3–40.0%) | R25N54 | *erm* (46) | Ser521Phe | >8 | >8 | >16 | 2 | 0.5 |
| TW26-99 | 2026 | 60 | 13 (40.6%; 23.7–59.4%) | R26N99 | *erm* (46) | Ser521Phe | >8 | >8 | >16 | 2 | 0.5 |

† Each representative strain was isolated using erythromycin-containing NANAT agar.
\* MIC: minimum inhibitory concentration, RFP: rifampicin, CAM: clarithromycin, AZM: azithromycin, DOXY: doxycycline, and MINO: minocycline

### 3.2 Modelled risk of missed resistance

For the four samples containing resistant colonies among the 32 picked colonies, the modelled probability of missing resistance with a single randomly picked colony ranged from 59.4% (TW26-99, p = 0.406) to 96.9% (TW25-04/TW25-05, p = 0.031) (Figure 2). Picking ten colonies reduced this risk to 0.5% for the highest-fraction sample but left it at 72.8% for the low-fraction samples.

**Fig. 2.**
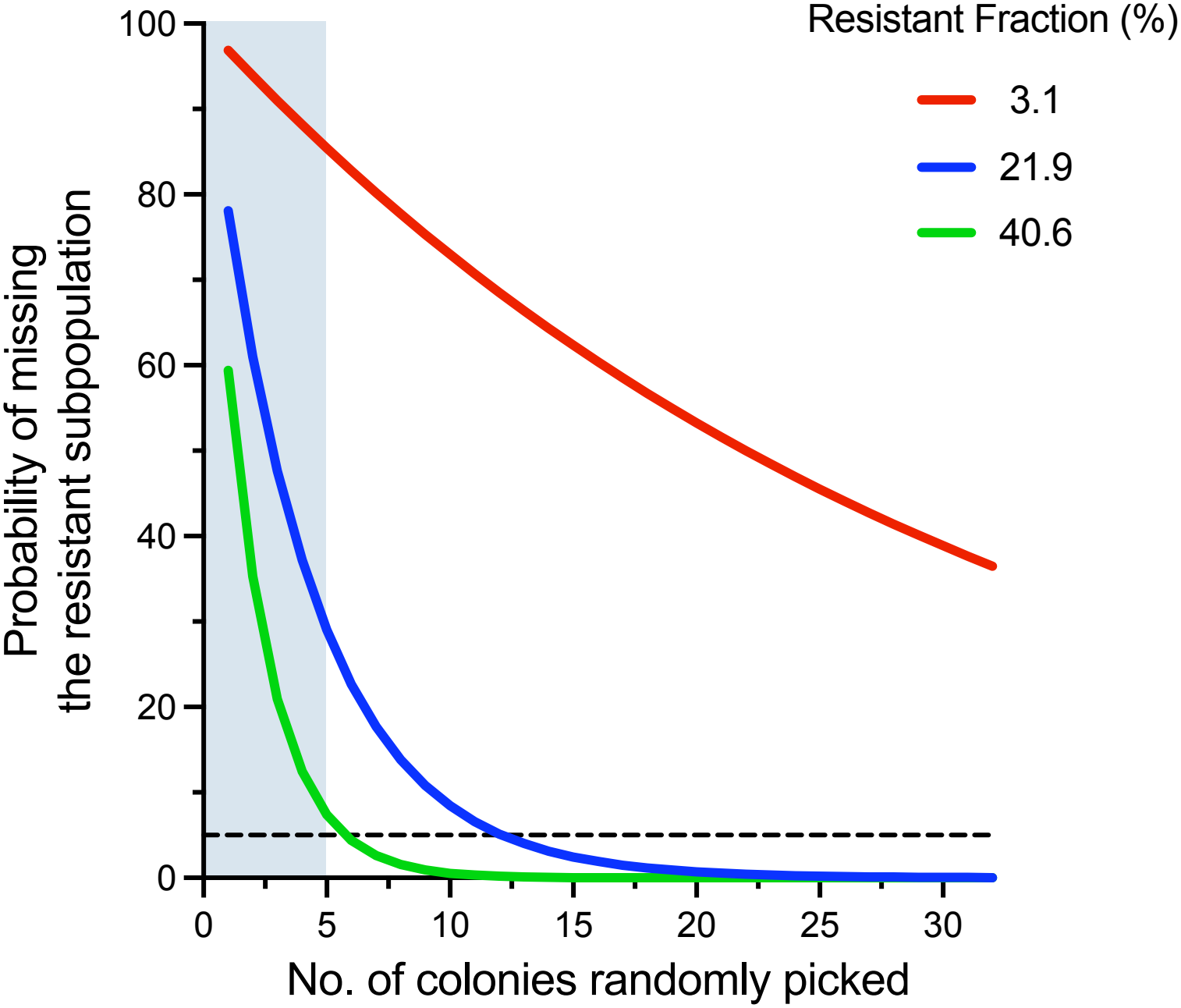
Modelled probability of failing to recover a macrolide-resistant colony as a function of the number of colonies picked at random, P_(miss)_ = (1 – p)^n^, for the four samples containing resistant colonies (resistant fractions 3.1%, 3.1%, 21.9%, 40.6%). The shaded band indicates the 1–5-colony range used in routine practice; the dashed line marks a 5% miss threshold. Samples TW24-72 and TW25-07 (0/32) are not plotted because resistance was undetectable by colony picking and was recovered only by direct plating on erythromycin-containing NANAT agar.

### 3.3 Performance of selective media for detecting resistant strains

On nonselective blood agar, all 32 randomly picked colonies per sample showed unrestricted growth, whereas on NANAT agar supplemented with 2 µg/mL erythromycin, only macrolide-resistant colonies grew and susceptible colonies were completely inhibited (Figure 1). In samples TW24-72 and TW25-07, where random picking of 32 colonies yielded zero resistant isolates, macrolide-resistant *R. equi* was detected only by direct plating onto erythromycin-containing NANAT agar.

### 3.4 Genetic characterisation and antimicrobial susceptibility profiles

All six representative isolates recovered on the erythromycin-containing NANAT agar possessed the *erm*(46) gene and showed high MICs both to clarithromycin (>8 µg/mL) and azithromycin (>16 µg/mL). Five out of the 6 representative strains also showed high MICs to rifampicin (>8 µg/mL) and possessed the specific *rpoB* point mutation, Ser521Phe. A representative strain R25N04, which was isolated from TW25-05, exhibited high MICs to macrolides (>8 µg/mL), yet retained a low MIC to rifampicin (0.25 µg/mL, corresponding to the wild-type range) with a wild-type *rpoB* sequence (Table 1). None of the representative strains showed high MICs to tetracycline derivatives: 2 µg/mL for doxycycline and 0.25-0.5 µg/mL for minocycline.

## 4. DISCUSSION

This study demonstrates the critical limitations of conventional protocols of antimicrobial susceptibility testing for *R. equi*. Because macrolide-susceptible and -resistant strains could coexist within the same airway samples, picking only a single colony from a non-erythromycin-containing agar plate resulted in a 59.4% to 96.9% probability of missing the resistant strain and issuing a false “susceptible” report in our tested samples. Indeed, even when 32 colonies yielded no resistant isolates, the upper 95% confidence bound of 10.9% indicated that a negative result from colony picking alone cannot rule out the presence of a clinically relevant resistant subpopulation.

Previous studies reported that multiple *R. equi* strains with different genotypes could be isolated from one clinical foal,^5,6^ and another study also reported that *R. equi* strains with different ribotypes, of which MIC values for rifampicin were varying, were isolated from one clinical foal.^7^ These facts could reflect simultaneous infection by diverse strains present in farm environments. Although we evaluated a small number of samples (n=6), our findings reinforce this concept of intra-host polyclonal infection and demonstrate that it directly translates to heterogeneity in macrolide susceptibility within individual tracheal wash samples. The proportion of resistant strains observed in these samples was relatively low (0–13 out of 32 colonies). Previous research has shown that clinical samples from antimicrobial-treated foals possessed a higher proportion of resistant isolates.^15^ Our tracheal wash samples were collected at the time of initial diagnosis, prior to extensive antimicrobial exposure, which likely explains these low proportions of resistant strains in this study. Once macrolide therapy is initiated based on a false-susceptible diagnosis, the massive susceptible population in the lungs is diminished, providing a profound selection pressure that allows the pre-existing, undetected resistant minority to rapidly proliferate. This mechanism inevitably leads to severe treatment failure and the further dissemination of resistant bacteria into the farm environment.

While our modelling indicates that picking and testing 10 to 30 colonies per sample would mitigate this risk, it is economically and logistically impractical for routine clinical laboratories. Therefore, we propose that the most reliable and pragmatic solution is direct primary dual-plating— simultaneously inoculating primary tracheal wash samples onto both standard and macrolide-supplemented selective media (e.g., standard NANAT and 2µg/mL of erythromycin-containing NANAT agar). This direct dual-plating approach aligns with established diagnostic strategies in human medicine, where direct screening on selective media is widely utilised to prevent missing resistant subpopulations, such as methicillin-resistant *Staphylococcus aureus*, vancomycin-resistant enterococci, and carbapenem-resistant Enterobacteriaceae.^16-18^ This approach offers overwhelming cost-effectiveness, requiring only a single additional agar plate at negligible extra expense, while enabling rapid, visual screening for macrolide-resistant *R. equi* colonies. By incorporating direct dual-plating into primary culture, laboratories can immediately detect macrolide-resistant sub-populations without random selection bias, allowing clinicians to make timely, appropriate therapeutic decisions before treatment failure and environmental contamination occur. As a practical consideration for implementing this protocol, *R. equi* colonies grow slightly more slowly on 2µg/mL of erythromycin-containing NANAT agar than on standard NANAT agar. Therefore, extending the incubation period is recommended to avoid false-negative readings; in the present study, standard NANAT plates were evaluated at 48 hours, while erythromycin-containing plates were incubated for up to 72 hours.

In Japan, the isolation of macrolide- and rifampicin-resistant *R. equi* belonging to the specific clonal lineage of multidrug-resistant strain, MDR-RE 2287, has been previously documented.^3^ Although the tracheal wash samples in this study were distinct from those in the previous report, representative isolates from 5 of the 6 samples simultaneously harboured the *erm*(46) gene and the *rpoB* Ser521Phe substitution. Together with their retained susceptibility to tetracycline derivatives (doxycycline and minocycline), these features are consistent with the characteristics of Japanese MDR-RE 2287 isolates carrying the *tetRA*(33)-deleted pRErm46 plasmid. These findings strongly suggest that this multidrug-resistant clone (MDR-RE 2287 harbouring the ΔClI-*tetRA*(33) pRErm46 plasmid) is currently disseminating across horse-breeding farms in Japan. Notably, in addition to this MDR lineage, a macrolide-resistant but rifampicin-susceptible strain was also isolated in this study. These findings highlight the co-existence of diverse resistant sub-populations and underscore the urgent clinical necessity of adopting routine screening protocols—such as macrolide-supplemented selective media—to reliably capture and monitor macrolide-resistant *R. equi* without selection bias.

In conclusion, *R. equi* populations in the tracheal wash samples of foals can be heterogeneous regarding antimicrobial susceptibility if macrolide resistant strains are involved in the infection. Picking single or a few colonies is inadequate to reliably detect macrolide-resistant *R. equi* strains and could pose a severe risk to equine welfare. We strongly advocate for the integration of macrolide-supplemented selective media into the standard diagnostic protocols for *R. equi* pneumonia.

## AUTHOR CONTRIBUTIONS

**Yuta Kinoshita**: Conceptualization; Data curation; Investigation; Methodology; Visualization; Writing – original draft. **Mariela Scortti**: Conceptualization; Visualization; Formal analysis; Writing – review & editing. **Jorge Val Calvo**: Conceptualization; Visualization; Formal analysis; Writing – review & editing. **Masato Sato**: Investigation; Resources; Writing – review & editing. **Wataru Sato**: Writing – review & editing. **Akiko Hirama**: Writing – review & editing; Supervision. **José A. Vázquez-Boland**: Conceptualization; Visualization; Formal analysis; Writing – review & editing; Supervision.

## DATA INTEGRITY STATEMENT

Yuta Kinoshita had full access to all the data in the study and takes responsibility for the integrity of the data and the accuracy of the data analysis.

## ETHICAL ANIMAL RESEARCH

Animal welfare/ethical statement: There was no ethical issue in this study. All experiments were conducted in accordance with ethical and welfare regulations of the Animal care committee of the Equine Research Institute.

## INFORMED CONSENT

Informed consent was obtained for study inclusion.

## REFERENCES

[1] Muscatello, G., Leadon, D.P., Klayt, M., Ocampo-Sosa, A., Lewis, D.A., Fogarty, U., Buckley, T., Gilkerson, J.R., Meijer, W.G. and Vazquez-Boland, J.A. Rhodococcus equi infection in foals: the science of ‘rattles’. Equine Vet J. 2007;39(5):470–478.

[2] Bordin, A.I., Huber, L., Sanz, M.G. and Cohen, N.D. Rhodococcus equi foal pneumonia: Update on epidemiology, immunity, treatment and prevention. Equine Vet J. 2022;54(3):481–494.

[3] Val-Calvo, J., Kinoshita, Y., Gibbons, J., Scortti, M., Niwa, H. and Vázquez-Boland, J.A. Multidrug-resistant Rhodococcus equi (MDR-RE): detection in East Asia confirms global spread. ASM Animal Microbiology. 2026;1(2):e00016–00025.

[4] Alvarez-Narvaez, S., Giguere, S., Cohen, N., Slovis, N. and Vazquez-Boland, J.A. Spread of Multidrug-Resistant Rhodococcus equi, United States. Emerg Infect Dis. 2021;27(2):529–537.

[5] Bolton, T., Kuskie, K., Halbert, N., Chaffin, K., Healy, M., Lawhon, S., Jackson, A. and Cohen, N. Detection of strain variation in isolates of Rhodococcus equi from an affected foal using repetitive sequence-based polymerase chain reaction. J Vet Diagn Invest. 2010;22(4):611–615.

[6] Morton, A.C., Begg, A.P., Anderson, G.A., Takai, S., Lammler, C. and Browning, G.F. Epidemiology of Rhodococcus equi strains on Thoroughbred horse farms. Appl Environ Microbiol. 2001;67(5):2167–2175.

[7] Takai, S., Takeda, K., Nakano, Y., Karasawa, T., Furugoori, J., Sasaki, Y., Tsubaki, S., Higuchi, T., Anzai, T., Wada, R. and Kamada, M. Emergence of rifampin-resistant Rhodococcus equi in an infected foal. J Clin Microbiol. 1997;35(7):1904–1908.

[8] Andersson, D.I., Nicoloff, H. and Hjort, K. Mechanisms and clinical relevance of bacterial heteroresistance. Nat Rev Microbiol. 2019;17(8):479–496.

[9] Vazquez-Boland, J., Val-Calvo, J. and Scortti, M. Update on emerging multidrug-resistant Rhodococcus equi. Vet Rec. 2024;194(6):e4071.

[10] Woolcock, J.B., Farmer, A.M. and Mutimer, M.D. Selective medium for Corynebacterium equi isolation. J Clin Microbiol. 1979;9(5):640–642.

[11] Riesenberg, A., Fessler, A.T., Erol, E., Prenger-Berninghoff, E., Stamm, I., Bose, R., Heusinger, A., Klarmann, D., Werckenthin, C. and Schwarz, S. MICs of 32 antimicrobial agents for Rhodococcus equi isolates of animal origin. J Antimicrob Chemother. 2014;69(4):1045–1049.

[12] Giguere, S., Berghaus, L.J. and Willingham-Lane, J.M. Antimicrobial Resistance in Rhodococcus equi. Microbiol Spectr. 2017;5(5):

[13] Erol, E., Scortti, M., Fortner, J., Patel, M. and Vazquez-Boland, J.A. Antimicrobial Resistance Spectrum Conferred by pRErm46 of Emerging Macrolide (Multidrug)-Resistant Rhodococcus equi. J Clin Microbiol. 2021;59(10):e0114921.

[14] Narvaez, S.A., Fernandez, I., Patel, N.V. and Sanchez, S. Novel Quantitative PCR for Rhodococcus equi and Macrolide Resistance Detection in Equine Respiratory Samples. Animals (Basel). 2022;12(9):

[15] Erol, E., Locke, S., Saied, A., Cruz Penn, M.J., Smith, J., Fortner, J. and Carter, C. Antimicrobial susceptibility patterns of Rhodococcus equi from necropsied foals with rhodococcosis. Vet Microbiol. 2020;242(108568.

[16] Perry, J.D., Davies, A., Butterworth, L.A., Hopley, A.L., Nicholson, A. and Gould, F.K. Development and evaluation of a chromogenic agar medium for methicillin-resistant Staphylococcus aureus. J Clin Microbiol. 2004;42(10):4519–4523.

[17] Adler, A., Navon-Venezia, S., Moran-Gilad, J., Marcos, E., Schwartz, D. and Carmeli, Y. Laboratory and clinical evaluation of screening agar plates for detection of carbapenem-resistant Enterobacteriaceae from surveillance rectal swabs. J Clin Microbiol. 2011;49(6):2239–2242.

[18] Delmas, J., Robin, F., Schweitzer, C., Lesens, O. and Bonnet, R. Evaluation of a new chromogenic medium, ChromID VRE, for detection of vancomycin-resistant Enterococci in stool samples and rectal swabs. J Clin Microbiol. 2007;45(8):2731–2733.

